# susieLMM improves statistical power and reduces false positives in RNA fingerprinting

**DOI:** 10.64898/2026.12.07.772064

**Authors:** Benjamin B. Chu, Meena Subramaniam, Sandra Melo Carlos, Shiqi Xie, William F. Forrest, Jake Yeung

**Affiliations:** Research & Early Development (gRED), Genentech, 1 DNA Way, South San Francisco, 94080, CA, USA

**Keywords:** Bayesian sparse regression, variable selection, confounding, RNA fingerprints, perturb-seq, CRISPR perturbation

## Abstract

Recent work has shown that RNA fingerprinting [1], which uses sparse regression models, can connect drug compound responses to genetic knockouts to elucidate drug mechanism of action, off-target effects, and crosstalk of signaling pathways. However, gene expression responses are often correlated, violating the independence-error assumption of standard regression models. We introduce susieLMM, an extension of Sum of Single Effects (SuSiE, [2]) that accounts for the gene-gene covariances using a linear mixed model. We justify this modification by showing it monotonically improves the mixed model variational evidence lower bound. In simulations, susieLMM reduces false discoveries and improves power, while remaining computationally efficient. We then validate this in a real cross-experiment CRISPRi analysis, where susieLMM reduces the number of false positives in negative controls while achieving slightly higher target rankings in perturbed cells. Finally, in a screen of 188 compounds, susieLMM predicted which drugs share an annotated target with greater precision than RNA Fingerprinting, but with slightly lower recall. These results support modeling gene-gene correlations explicitly in applications that match expression responses to reference profiles.

## 1 Introduction

Perturbation experiments reveal how cells respond to treatments, such as a change in gene activity or in their environment. Such perturbations can take many forms, including silencing or activating a gene [3, 4, 5, 6], treating cells with a small-molecule drug [7], stimulating them with a cytokine [8], or altering an environmental condition [9, 10]. Coupling these interventions with high-content phenotype profiling, such as imaging [11] or gene expression [12], provides a common readout of cellular responses.

Recent work based on RNA fingerprinting [1] has shown that the gene expression response to a drug can be effectively modeled as a combination of responses to genetic perturbations. Such analyses can therefore match complex perturbations, such as a drug response, to a small set of relatively interpretable perturbations, such as genetic perturbations. This strategy offers a systematic way to decompose compound response into simpler, perhaps mechanistic, insights.

The matching part of the RNA fingerprinting framework is often a variable selection method that infers a sparse set of reference “fingerprints” (using e.g. 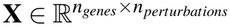 from Perturb-seq) that explains a query response vector (e.g. 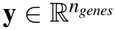 from drug compound perturbations). In our mental model, it is helpful to think of *X*_*i j*_ as the effect of perturbation *j* on gene *i*, and *y*_*i*_ as the effect of the drug on gene *i*. This variable selection step is typically carried out via sparse regression approaches, such as SuSiE [2, 1] or elastic net [13, 14]. Implicitly in these off-the-shelf models, the residual errors in the fit 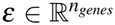 are uncorrelated between genes. However, genes are often co-expressed and organized into regulatory modules [15] (Figure 1A), so the rows of **X** and **y** are often correlated, which can inflate false positives.

**Figure 1:**
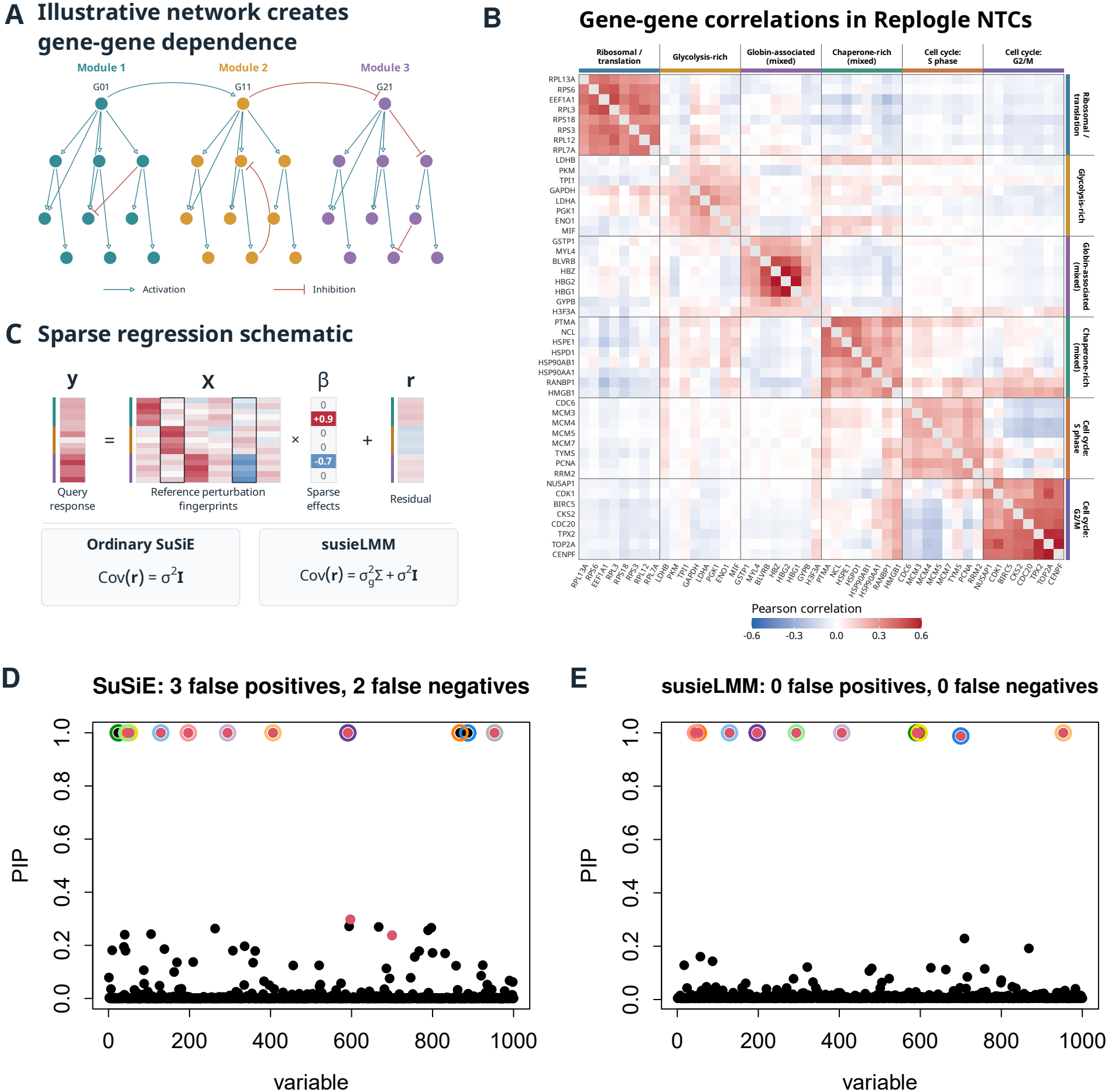
Gene-gene dependence motivates sparse regression with structured residual covariance. (A) Illustrative gene-gene network to describe how gene-gene correlation can arise. (B) Pearson correlations among 48 genes in six functional groups, estimated from NTCs from Replogle et al. Perturb-seq dataset. (C) Variable selection methods model a query gene expression response as a sparse combination of reference perturbation fingerprints. Genes are rows and candidate perturbations are columns. SuSiE and susieLMM differ in their residual-covariance models. (D,E) PIPs from a simulation with 1000 genes in 100 correlated blocks, 1000 predictors and ten causal effects. Red dots mark causal predictors; circles indicate membership in 95% credible sets.

To make the problem concrete, we looked for correlated gene-gene modules from a Perturb-seq dataset from Replogle et al. [16], and analyzed the non-targeting control cells (NTCs). We found biologically relevant modules that covary in the unperturbed state (Figure 1B), suggesting that such covariance structure should be incorporated into modeling frameworks. Our method, susieLMM, accounts for this dependence by modeling structured residual covariance in a linear mixed model framework (Figure 1C). To see how these structures affect sparse regression in a controlled setting, we simulate *n* = 1000 genes (rows of **X** and **y**) arranged into correlated blocks and *p* = 1000 features (columns of **X**). Then, we simulate the response **y** such that there are 10 true causal predictors (details in section 3.1). Standard SuSiE, which treats the residual errors as independent, missed 2 causal predictors and returned 3 false positives (panel D), whereas susieLMM recovered all ten causal predictors with 0 false positives (Figure 1E). Thus, standard variable selection methods in RNA fingerprinting workflows may inflate false positives and have lower power.

We therefore introduce susieLMM as a Sum of Single Effects Linear Mixed Model designed to perform sparse Bayesian regression with correlated residual errors. In RNA fingerprinting, the regression relates a query profile measured across *n* genes to *p* reference perturbation fingerprints. The software builds on top of the original susieR package, performing successive block updates between the mean effects ***β*** (using the original susie function after proper rotation) and variance components (treated as hyperparameters). These block updates monotonically improve the LMM variational evidence lower bound (ELBO). Computationally, this approach requires an initial eigen-decomposition scaling as *O* (*n*^3^), but the remaining updates to ***β*** and variance components scale linearly in *n* and *p*. Together, these properties make susieLMM a practical extension of SuSiE when gene-gene correlations (or correlated samples in general) cannot be ignored.

## 2 Method

SuSiE [2] assumes a Bayesian linear model

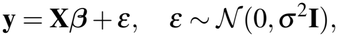

with a sum-of-single-effects (SuSiE) prior on ***β***:

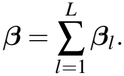

Each ***β***_*l*_ has exactly 1 non-zero element with effect size 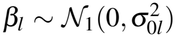, see the original paper [2] for its detailed description and motivation. One convenient advantage of SuSiE is that it is relatively robust to the sparsity parameter *L*, so computationally it can be set to some plausible upper bound (e.g. *L* = 20) without needing cross-validation.

In the RNA fingerprinting setting [1], 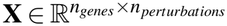 contains reference fingerprints and 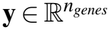 is a query response (e.g. a vector of differential expression per gene). The linear model assumes the underlying errors *ε* are uncorrelated, but this assumption is violated because expression between genes is often correlated (Figure 1B). Such gene-gene correlations are essentially confounders, and not adjusting for them represents a case of model mis-specification.

### 2.1. A linear mixed model

Linear mixed models are widely used in statistical genetics to account for population structure and relatedness [17, 18, 19]. Inspired by this literature, susieLMM has the following model

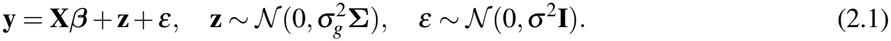

**z** is a random effect term that captures the covariance among rows (genes) of **y**, where the gene-gene covariances are provided by a known positive semidefinite matrix **Σ**.

Under this model,

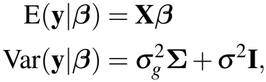

so we effectively partitioned the variance of **y** into its structured 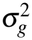 and unstructured *σ*^2^ components (i.e. those that can be explained by gene-gene correlations vs pure background noise). Parameters to be estimated are ***β***, *σ*^2^, and 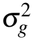, while **Σ** is assumed fixed throughout. This can be achieved by maximizing the likelihood, or evidence lower bound, defined by these conditional moments. We will do so via block updates.

### 2.2. Mean effect estimation via whitening + vanilla SuSiE

Suppose 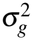 and *σ*^2^ are known (again, **Σ** is assumed fixed throughout) and we wish to estimate ***β***. First we use 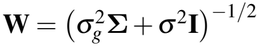 to rotate the data:

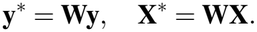

Both **y**\* and **X**\* have the same dimensions as the original **y** and **X** respectively, but the whitened data now has distribution

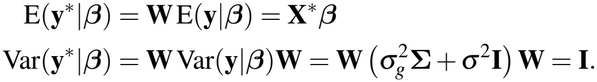

Thus

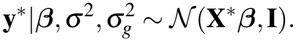

In particular, rows of **y**\* are no longer correlated. This means that, conceptually, one can update ***β*** by running a single iteration of standard SuSiE on (**y**\*, **X**\*). Note that each new estimate of 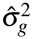 and 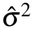 forms a different **W**, which makes it seem like each update requires a separate matrix inversion. In practice, we apply a computational trick so that the required rotation can be done in *O* (*np*) time rather than *O* (*n*^3^), assuming the eigendecomposition of **Σ** has been precomputed. Details are deferred to Supplemental S1.

### 2.3 Variance component estimation

Now suppose we wish to update 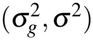, while holding the current variational posterior *q* fixed. Let 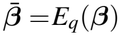 denote the current posterior mean (e.g. output of an outer SuSiE iteration). We can update 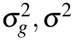 by maximizing the evidence lower bound (ELBO):

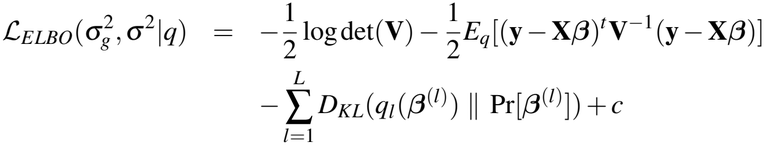

where 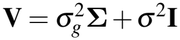 and 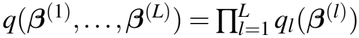 is the variational posterior. Because the prior for ***β*** does not depend on 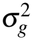 or *σ*^2^, the KL divergence term is fixed under the variational posterior *q*(***β***). Thus,

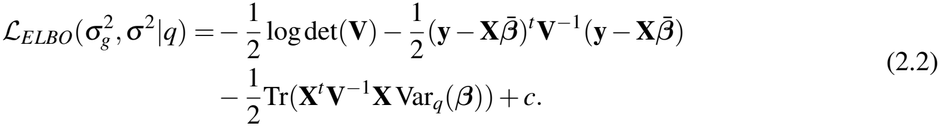

The correction term Tr(**X**^*t*^ **V**^−1^**X** Var_*q*_(***β***)) accounts for the variability of predictions due to uncertainty in ***β***. As the posterior for ***β*** becomes sharper, Var_*q*_(***β***) → 0, and *L*_*ELBO*_ converges to the Gaussian profile likelihood.

At first glance, maximizing equation (2.2) is a 2D optimization problem. Fortunately, we can apply the “ratio trick” [20, 21] and eigendecomposition to **Σ**, so that it reduces to an efficient 1D optimization, see Supplemental section S1 for details. Although this *n*-dimensional eigendecomposition only has to be done once, it is still a computational bottleneck when *n* ≥ 20000. Low rank approximations can alleviate this issue but we do not pursue them in the current manuscript.

The final algorithm is summarized as Algorithm (2) in the supplement.

### 2.5 Convergence and monotonicity of ELBO

For fixed variance components, the whitened SuSiE ELBO differs from the mixed-model ELBO only by a term constant in *q* and the sparse-prior parameters, so SuSiE’s coordinate-ascent updates also improve the mixed-model ELBO. As a result, these alternating updates produce a nondecreasing ELBO. Furthermore, the ELBO is bounded above under the constraints 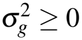 and *σ*^2^ ≥ *ε >* 0 for some small constant *ε*. Thus, this sequence converges by the monotone convergence theorem.

### 2.5 Related methods extending SuSiE

SuSiE-inf [22] is a special case of susieLMM when **Σ** ∝ **XX**^*t*^. Their model is

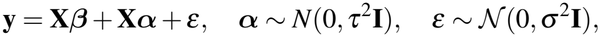

where ***α*** captures small (infinitesimal) effects. A straighforward computation reveals

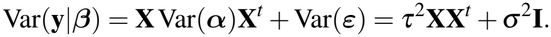

So when **Σ** ∝ **XX**^*t*^, SuSiE-inf is equivalent to susieLMM (2.1). This means that when **X** and **y** are measured in the same experiment/modality, running SuSiE-inf may be sufficient to account for background gene-gene correlations, assuming that **XX**^*t*^ is a good empirical estimate for it. However in our practical application, **X** and **y** could be measured in different experiments, cell lines, or modalities, so the row correlation structure of **y** is generally not the same as the correlation structure observed in **X**.

SuSiE-ash [23] replaces the SuSiE-inf prior on ***α*** with the ash [24] (mixture of univariate Gaussian) prior. It allows more flexible modeling of weak and moderate effects through the same **X*α*** term, but as a consequence, it does not directly account for covariance structures that arise separately between **y** and **X**.

Another related approach is SuSiE-adj [25], which uses an LMM to obtain adjusted association statistics and an adjusted LD (linkage disequilibrium) matrix, then supplies these to summary-statistics-based SuSiE [26]. In this approach, the covariance adjustment and marginal LMM regression are done separately, and are subsequently combined through susie_rss. Although this pipeline could in principle be adapted for our purposes, it requires 3 separate pre-processing and fitting stages, with the covariance adjustment fixed before fine-mapping. We instead update the variance components and the sparse effects within a single fit.

Finally, we also included PC-corrected SuSiE (PC-SuSiE) as a baseline comparison method. PC-SuSiE applies PCA (principal component analysis) to unperturbed cells, such as NTCs, to identify baseline variation and remove it from the response **y**. Here, the control observations are taken from the experiment that generated the response **y**.

### 2.6 Estimating the covariance matrix

Throughout this work, **Σ** is treated as a fixed input to susieLMM. Covariance estimation in high-dimensional settings is known to be difficult and is an independent research topic from our problem, see [27, 28] for recent reviews. Nevertheless, Supplemental S3 provides a workflow that we used in our applications, following common use cases. The important point to remember is that **Σ** should be estimated from the query dataset that produced the response **y**, for example based on DMSO control cells or NTCs.

## 3 Results

### 3.1 susieLMM controls false discoveries when gene-gene covariance is known

To test whether modeling gene-gene dependence is useful when the background covariance is known, we simulated reference fingerprints and query responses under four covariance structures and supplied the ground truth covariance to susieLMM (we explore performance with estimated covariances in the next section). We expanded the example in Figure 1 to independent rows (Identity), exchangeable blocks (Block), Erdos-Renyi random graphs (ER), and an autoregressive model (AR1). For every condition, we used 100 replicates with *n* = *p* = 1000, divided the rows into 100 independent modules of size 10, and selected 10 causal predictors. We varied the structured-background variance over 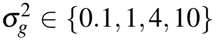 and compared ordinary SuSiE [2], SuSiE-inf [22], SuSiE-ash [23], and susieLMM, all with *L* = 20. Power was the fraction of causal variables covered by at least one 95% credible set, and empirical FDR (false discovery rate) was the fraction of returned credible sets containing no causal variable. Details for this simulation is provided in Supplemental Section S2.

The result is depicted in Figure 2. In the Identity case, ordinary SuSiE, SuSiE-inf, and susieLMM agreed as expected, while SuSiE-ash was less powerful. Under structured covariance, the empirical FDR of ordinary SuSiE and SuSiE-ash generally increased with increasing structured variance 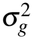, whereas SuSiE-inf and susieLMM remained calibrated. For example, in the Block setting at 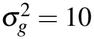, ordinary SuSiE and SuSiE-ash had empirical FDRs of 0.495 and 0.527, respectively, compared with 0 for SuSiE-inf and 0.001 for susieLMM. susieLMM generally matched or modestly exceeded the power of SuSiE-inf at the larger structured-variance values, likely because it was given the population covariance matrix.

**Figure 2:**
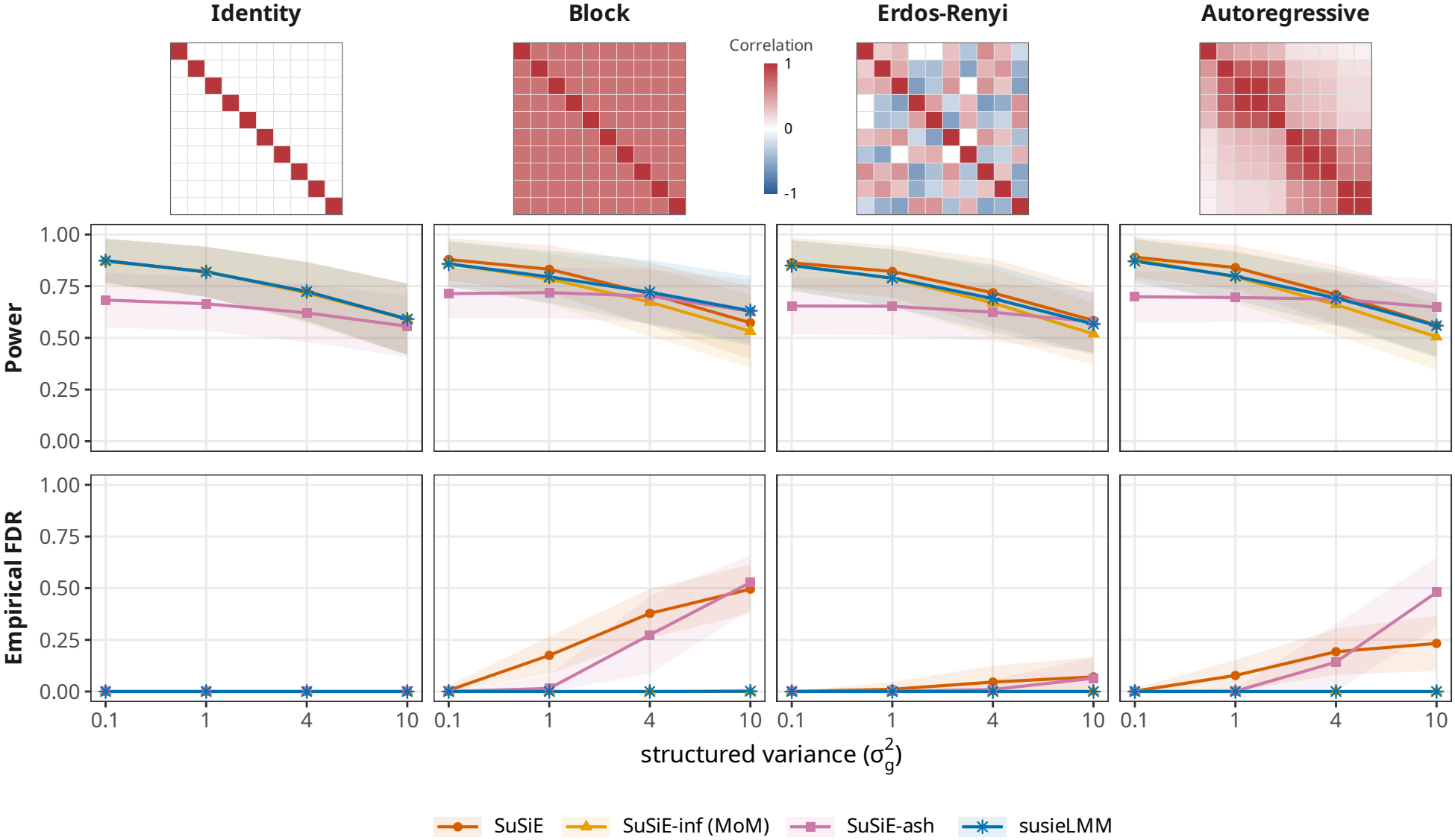
Accounting for row covariance controls false discoveries. Comparison of various SuSiE-like methods across different correlation structures and confounding variance 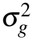 (in all cases unstructured noise *σ*^2^ = 1). As structured background variance increased, empirical FDR became inflated for standard SuSiE and SuSiE-ash. SuSiE-inf and susieLMM controlled FDR across the evaluated 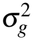 values because they separated structured covariance from background noise. Points are means over 100 replicates and ribbons show ± 1 standard deviation. The true correlation matrix **Σ** was supplied to susieLMM.

### 3.2 Estimating covariance from query experiment maintains FDR control when backgrounds differ

In practice, the reference and query experiments often have different transcriptional backgrounds, for example when mapping between different experiments, cell lines, or data modalities. This is one of the main motivations for developing susieLMM.

Here we simulated different gene-gene covariance structures in the reference fingerprints and query background, and estimated the query covariance from independent control profiles. We divided 1000 genes into 100 blocks, and within each block, genes were correlated when the program was active and independent otherwise. Different programs were active in the reference and query, with some overlap, so the background covariance estimated from **X** did not match those in **y** (see Supplemental Section S2 for details). In each of 100 replicates, we estimated the query covariance by shrinkage using 1000 independently generated control profiles and supplied it to susieLMM. We also included PC-SuSiE (Methods), which removed the top 30 PCs estimated from the same controls from the response before fitting ordinary SuSiE, leaving the reference fingerprints unchanged.

The result is shown in Figure 3. When the structured background was weak, all methods performed similarly. As structured variance 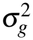 increased, however, ordinary SuSiE, SuSiE-inf, and SuSiE-ash produced more false discoveries and lost power, whereas susieLMM maintained near-zero empirical FDR and generally greater power despite not knowing the query covariance. PC-SuSiE reduced false discoveries relative to ordinary SuSiE but did not fully restore FDR control. It also retained less power than susieLMM under strong background variation. These results demonstrate the benefit of estimating the background covariance from the dataset that produced the query rather than using the average covariance of the reference fingerprints.

**Figure 3:**
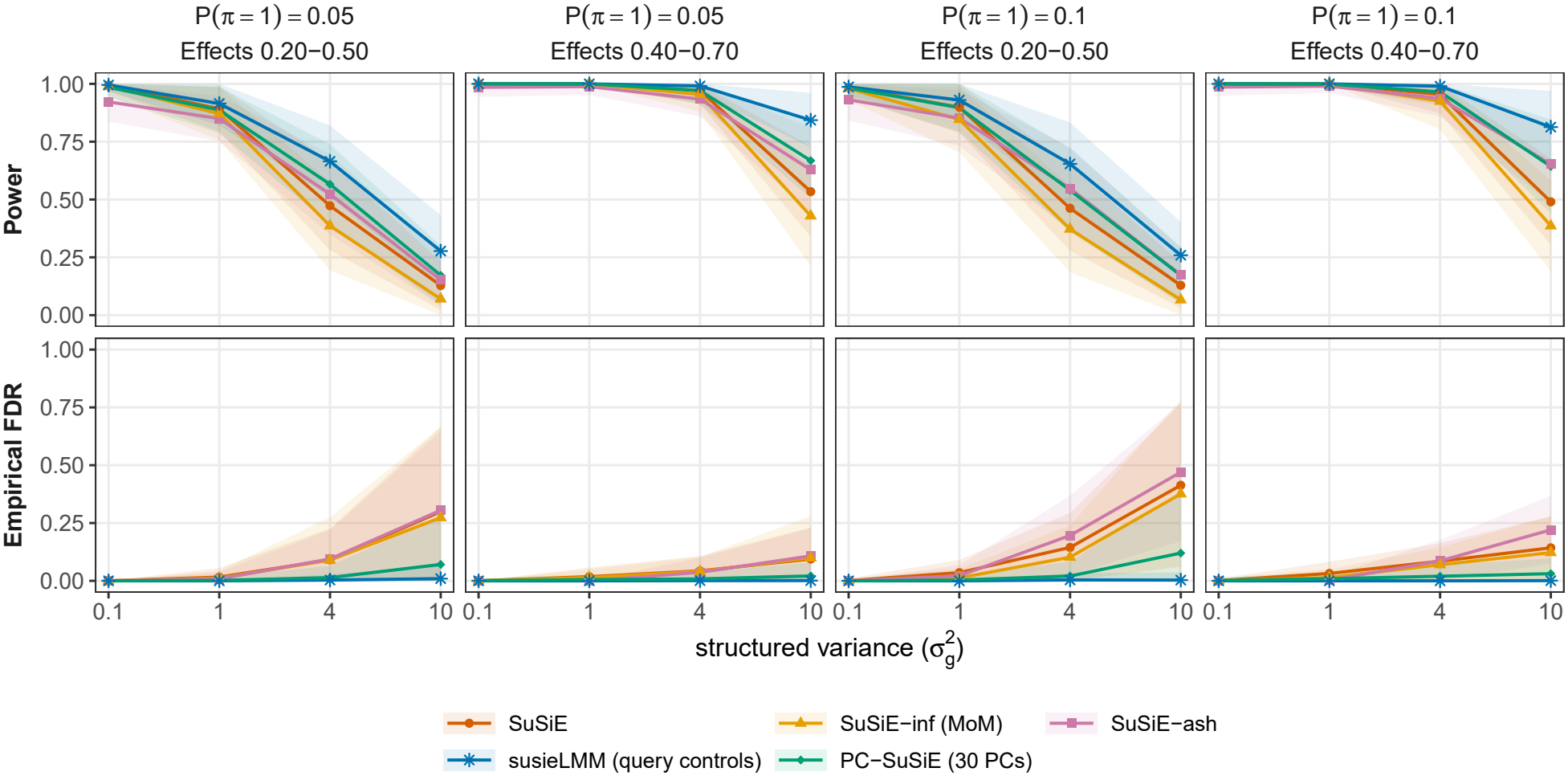
Query-specific covariance improves power and controls false discoveries. As structured background increased, susieLMM generally retained greater power (top) and near-zero FDR (bottom), whereas the competing SuSiE-like methods lost power and produced more false discoveries. susieLMM was supplied with a shrinkage covariance estimate, not the true population covariance. Points show means over 100 replicates and ribbons show *±*1 standard deviation.

### 3.3 Weak gene-gene correlation can “accumulate”, driving FDR inflation

To test whether individually weak gene-gene correlations should still be modeled, we repeat the Block simulation of Figure 2 but fixed within-block correlation at *ρ* = 0.1. Further, we allow the block sizes to grow proportionally with respect to the number of genes, which makes the eigenvalue of the covariance matrix depend on block size. We use exchangeable blocks while allowing the number of genes to vary *n* ∈ {100, 500, 1000, 5000, 10000} and 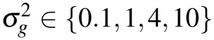. susieLMM received a shrinkage covariance estimate, see Supplemental Section S2 for details.

The result is shown in Figure 4. At *n* = 100, all four methods had empirical FDR near zero. As *n* increased, however, FDR rose sharply for ordinary SuSiE and more moderately for SuSiE-ash and SuSiE-inf. At *n* = 10000 and 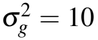, empirical FDR was 0.206 for ordinary SuSiE, 0.104 for SuSiE-ash, 0.016 for SuSiE-inf, and 0 for susieLMM. susieLMM maintained strict FDR control while matching or exceeding the power of the competing methods. SuSiE-inf failed to converge for at least one condition in 15 of the 100 replicates, whereas susieLMM converged in all cases. This simulation suggests that incorporating row relatedness can be important even when individual correlations appear weak.

**Figure 4:**
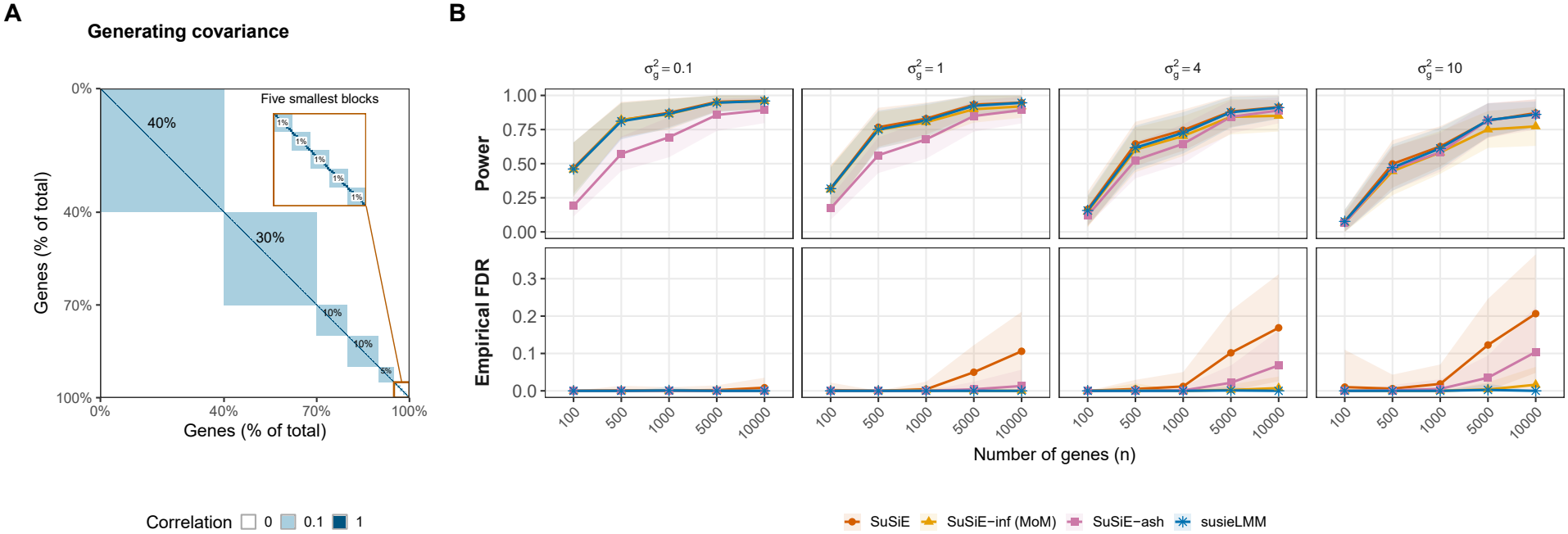
Weak sample correlations can accumulate with increasing sample size, driving FDR inflation. **A**: The generative covariance is block structured with varying sizes. Within-block correlations are fixed at *ρ* = 0.1. The inset is magnifying the smallest 5 blocks on the bottom right. **B**: Comparison of power (top) and empirical FDR (bottom) for ordinary SuSiE, SuSiE-inf (MoM), SuSiE-ash, and susieLMM across sample sizes (*n*) and structured variance levels 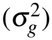. As *n* increased, ordinary SuSiE and SuSiE-ash exhibited increasing FDR, whereas susieLMM remained calibrated without sacrificing power. Points show means and ribbons show ± 1 standard deviation. SuSiE, SuSiE-ash, and susieLMM summaries use all 100 replicates. susieLMM used a shrinkage covariance estimate from **X**, normalized to have mean diagonal one.

To understand this phenomenon, consider the eigenvalues and eigenvectors of **Σ**, denoted by ***λ*** and **U**. If 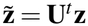, then 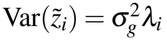. Thus, small pairwise correlations can still create a high-variance direction when the largest eigenvalue of **Σ** grows with *n*. In this example, the largest eigenvalue is 1 + (*n*_*m*_ − 1)*ρ* for a block of size *n*_*m*_, which increases as the block size *n*_*m*_ grows. Standard SuSiE can then attribute variation along that direction to whichever predictor happens to correlate with it. Additional details are given in Supplemental Section S4. The accumulation effect is therefore not specific to block covariance: it can arise whenever the largest eigenvalue of **Σ** scales with sample size *n*.

### 3.4 Cross-experiment validation using independent CRISPRi perturb-seq datasets

We next evaluated susieLMM using single-cell expression profiles from a CRISPRi titration experiment [29]. We mapped these profiles to an independent set of reference fingerprints derived from the Replogle genome-wide CRISPRi screen [16], available through the RNAFingerprintingData R package [1]. After aligning the query and reference data, **X** contained 7559 rows (genes) and 4098 columns (perturbation fingerprints). Each query response **y**_*i*_ was the normalized expression profile of one cell. We compared ordinary SuSiE, susieLMM, and PC-SuSiE on the same inputs, estimating **Σ** and PCs from NTCs in the query experiment (Supplemental Section S3).

We first used the 2,110 NTCs as negative controls. We randomly divided them into five folds of size 422. For each held-out fold, we estimated **Σ** for susieLMM and the principal components for PC-SuSiE using the other 1,688 cells. Then we ran susieLMM, ordinary SuSiE, and PC-SuSiE and summarize each regression by its maximum PIP. This value should be 0 for NTCs in an ideal scenario (dashed line in Figure 5A). On average susieLMM returned mean PIP summaries at 0.210, which is smaller than 0.311 for ordinary SuSiE and 0.226 for PC-SuSiE (Figure 5A).

**Figure 5:**
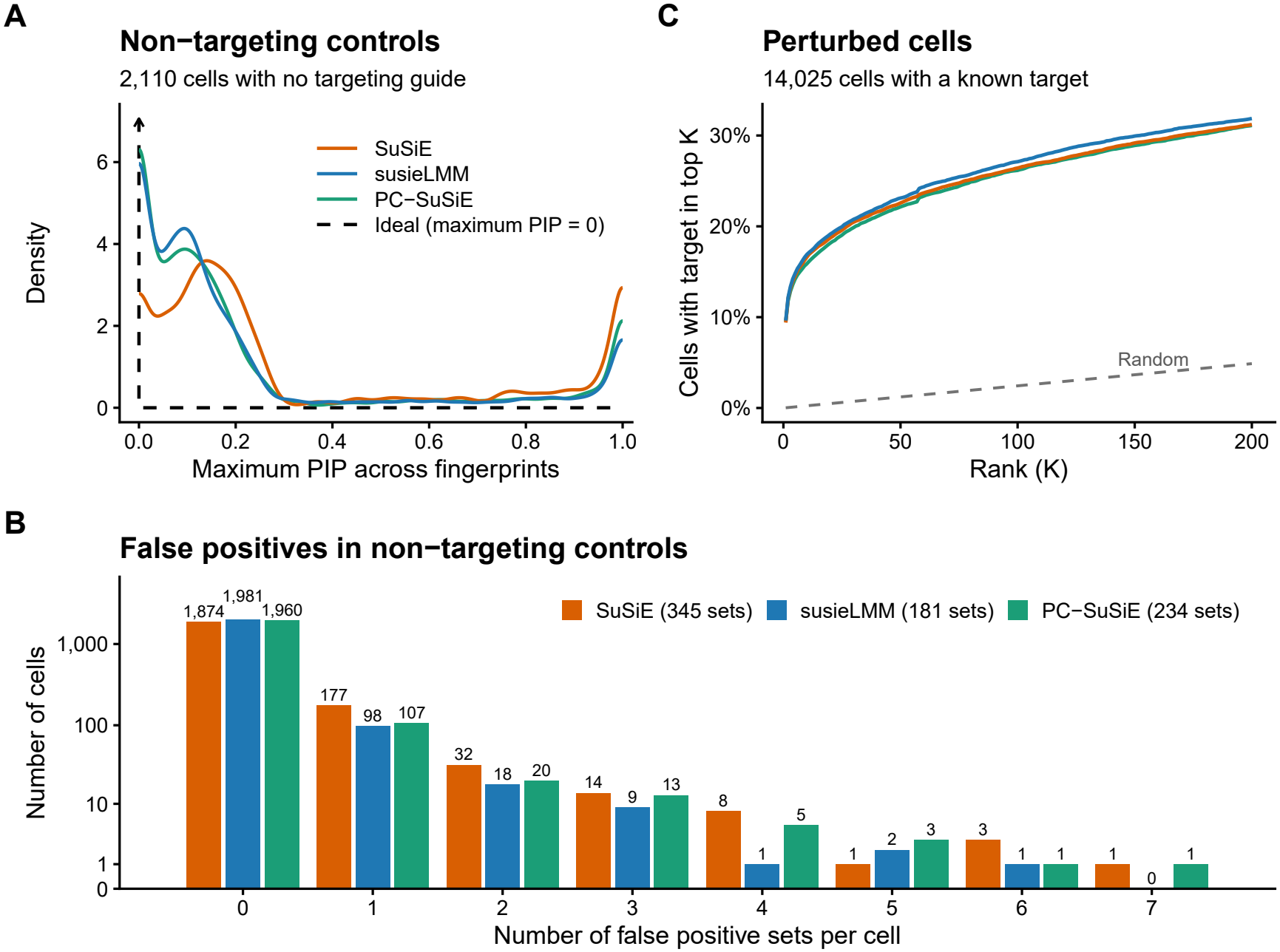
susieLMM returns fewer false positives in negative controls while maintaining similar target rankings in perturbed cells. We regressed each Jost cell profile (**y**) onto the Replogle perturbation fingerprints (**X**). **(A)** Distribution of the maximum posterior inclusion probability (PIP) across fingerprints for each of 2,110 NTCs. Dashed line represents the best possible performance, where all max PIPs are zero. **(B)** Number of NTC cells binned by the number of 95% credible sets theyabst formed. Each returned set counts as one false positive, regardless of how many fingerprints it contains. **(C)** Percentage of 14,025 perturbed cells whose known target ranks among the top *K* fingerprints by PIP. The gray dashed line shows the percentage expected under random ranking.

We also used NTCs to compare the number of false positives across methods. We counted each 95% credible set returned in an NTC cell as one false positive (Figure 5B). susieLMM formed the fewest number of false positive credible sets (181 sets in 129 cells, 6.1% across all NTCs) compared to ordinary SuSiE (345 sets in 236 cells, 11.2% of NTCs) and PC-SuSiE (234 sets in 150 cells, 7.1%). Further, at counts above one false positive per cell, susieLMM generally had the fewest cells. Both adjustments reduced false positives, with susieLMM returning 48% fewer sets than ordinary SuSiE.

As a positive control, we considered the 14025 cells whose perturbed gene was represented in the reference. We measured Top-*K* accuracy as the fraction of cells in which the known target ranked among the top *K* fingerprints by PIP. The three methods gave similar results (Figure 5C), with susieLMM forming the highest top-K accuracy across the board. Top-200 accuracy was 31.2% for ordinary SuSiE, 31.9% for susieLMM, and 31.1% for PC-SuSiE, while Top-1 accuracy was 9.4%, 9.6%, and 9.5%, respectively.

In this example, susieLMM returned fewer false positives in NTCs and achieved modestly higher target rankings in perturbed cells. Note we omitted the full RNA Fingerprinting pipeline in this comparison because their workflow does not expose the raw PIPs used in this evaluation. In the following section, we compare gene assignments from all four methods.

### 3.5 Cross-modality perturbation mapping in a chemical screen

We then considered a cross-modality application, mapping chemical perturbations to genetic perturbations. We used K562 profiles from the sci-Plex drug screen [7], which measured 188 compounds at four doses, and the Replogle CRISPRi data [16] as reference. After SCTransform normalization and gene alignment, the data contained 7720 genes and 4098 reference fingerprints. We formed one pseudobulk response per drug-dose condition by summing scaled Pearson residuals and subtracting the DMSO-control mean multiplied by the number of cells. Ordinary SuSiE and susieLMM used the same 752 responses and fingerprints, with *L* = 20. As in the preceding application, susieLMM used a shrinkage covariance matrix estimated from query controls and normalized by its mean diagonal (Supplemental Figure S4). Preprocessing and fitting details are given in Supplemental Section S6.

For comparison we included PC-SuSiE and the full RNA Fingerprinting pipeline with its default settings [1]. PC-SuSiE follows RNA Fingerprinting pipeline’s PC correction, giving us a better baseline to compare with SuSiE and susieLMM without its more complicated pre/post-processing steps, which additionally screens candidate fingerprints, accounts for uncertainty in the reference profiles, filters credible sets, and constructs joint fingerprints. Thus, the comparison with RNA Fingerprinting evaluates complete analysis workflows, whose differences extend beyond the regression model.

We assessed these results according to agreement with pharmacological annotations. Because these annotations name a target family or mechanism, and an inferred fingerprint can reflect a downstream response, we assessed agreement by asking whether compounds that shared a fingerprint also shared a target annotation. More specifically, we pooled each compound’s credible-set genes across the four doses and compared all 17578 compound pairs. We predicted a relationship when two compounds shared at least one credible-set gene, and treated the 979 pairs sharing an annotated target as positives. Precision was the fraction of predicted pairs sharing an annotated target, while recall was the fraction of these 979 annotated pairs recovered, see Supplemental S6 for details.

The result is shown in Figure 6A. SuSiE, susieLMM, PC-SuSiE, and RNA Fingerprinting had precisions of 11.7%, 55.7%, 44.5%, and 46.1%, respectively, with recalls of 29.2%, 15.5%, 17.0%, and 17.0%. Compared with RNA Fingerprinting, susieLMM increased precision by 9.6 percentage points, with a smaller absolute decrease in recall of 1.4 percentage points (computed from the unrounded values). susieLMM predicted 273 drug pairs, including 152 annotation-positive pairs, compared with 360 and 166 for RNA Fingerprinting. Thus, the higher precision was accompanied by a modest reduction in the number of recovered annotated pairs. PC-SuSiE had precision and recall similar to the full pipeline, showing that control-PC correction accounted for much of this difference. Note, these results describe a precision–recall tradeoff where target annotation is imperfect.

**Figure 6:**
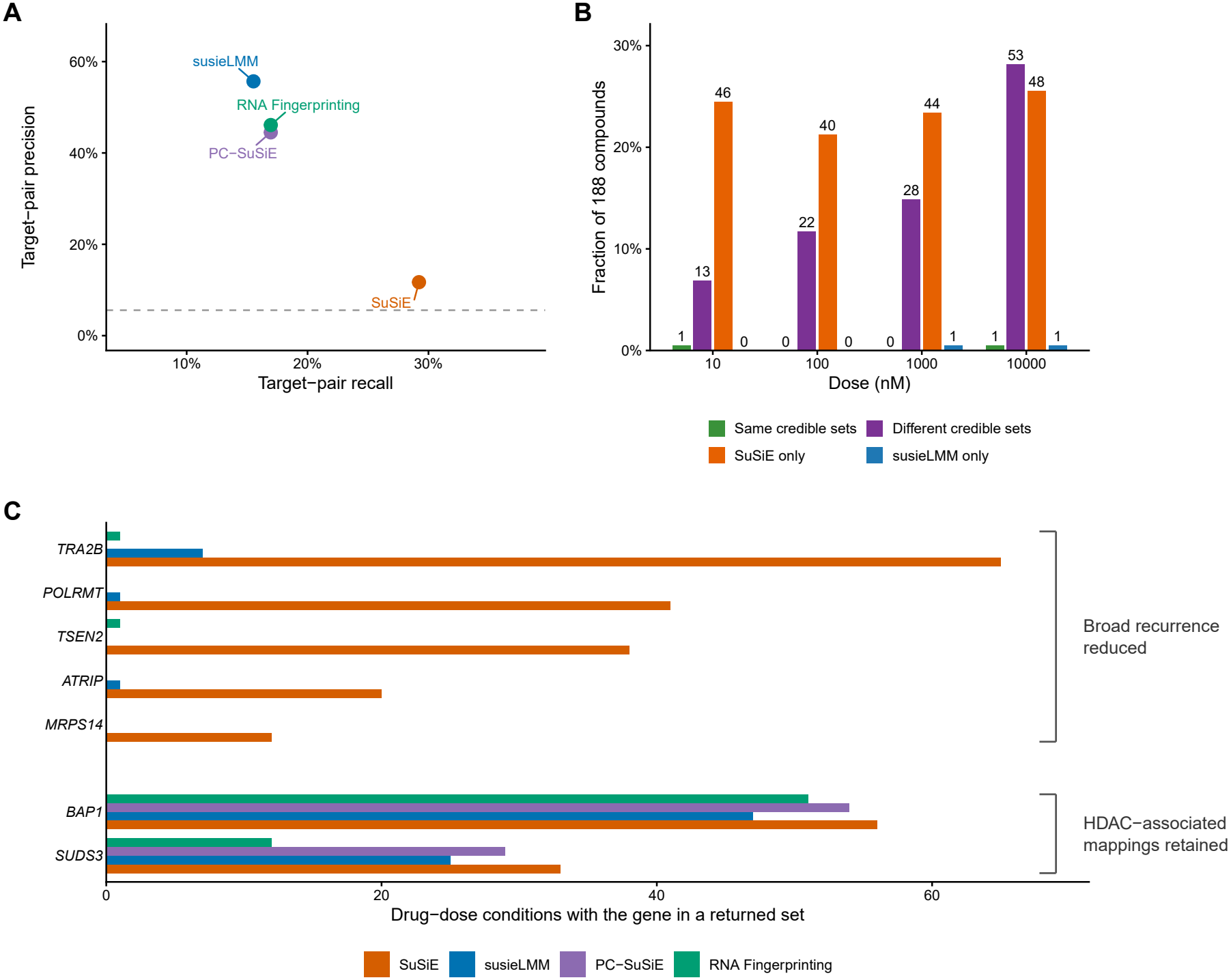
Inferring drug mechanism-of-action by regressing drug effects onto Replogle genome-wide CRISPRi data. Results cover 188 drugs at four doses. Note the ground truth annotations are imperfect, so the precision/recall values should be interpreted with caution. **A**: Drug-pair precision and recall, pooling credible-set genes across doses and using shared target annotations as the reference. The dashed line shows the proportion of pairs sharing an annotated target (5.6%). **B**: SuSiE vs susieLMM outcomes at each dose, expressed as fractions of all 188 compounds. **C**: Number of drug-dose conditions containing each of eight representative genes in a returned set, counting each gene once per condition.

We next examined how the assignments differed across doses (Figure 6B). SuSiE and susieLMM disagreed for 31.4% of compounds at 10 nM (59 of 188), increasing to 54.3% at 10,000 nM (102 of 188). Most of this increase came from conditions in which both methods returned credible sets but selected different set collections (13 conditions at 10 nM versus 53 at 10,000 nM). We suspect a large dose introduces broad toxicity response which SuSiE attributes to specific genetic perturbations, although based on the annotation itself we cannot distinguish toxicity-related responses from a genuine signal.

We highlight a few specific genes in Figure 6C to illustrate these differences. Ordinary SuSiE returned *TRA2B, POLRMT*, and *TSEN2* in 65, 41, and 38 conditions, compared with 7, 1, and 0 for susieLMM. In contrast, SuSiE returned *BAP1* and *SUDS3* in 56 and 33 conditions, whereas susieLMM returned them in 47 and 25 conditions, respectively. Thus, some broad associations became less frequent under susieLMM, while these examples associated with HDAC-related compounds were largely retained.

Full results of this analysis is available as Supplemental File 1.

## 4 Discussion

We introduced susieLMM to account for residual row covariance in sparse Bayesian regression, motivated by applications to RNA fingerprinting [1]. The method accepts a design matrix **X**, a response **y**, and a covariance matrix **Σ**, which can be estimated from controls in the query experiment. Our simulations show that accounting for structured background variation can reduce false discoveries and improve power when the supplied covariance represents that background.

In the CRISPRi experiment, both susieLMM and PC-SuSiE reduced maximum PIPs in NTCs while maintaining similar rankings of known targets. susieLMM had the lowest observed NTC assignment rate, nearly halving the fraction with at least 1 credible set relative to SuSiE. In the chemical screen, it offered higher precision than RNA Fingerprinting (55.7% vs 46.1%) and a modest decrease in recall (15.5% vs 17.0%). Note these comparisons are not ideal, since drug-pair annotations are incomplete in practice. The dose and recurrent-gene examples therefore represent proof-of-concepts.

These findings suggest that susieLMM should complement existing perturbation analyses. RNA Fingerprinting is a full pipeline that combines preprocessing, candidate screening, regression, reference-uncertainty propagation, and credible-set filtering. susieLMM addresses the regression step by explicitly modeling residual covariance. Our result suggests that incorporating susieLMM as an alternative regression engine within RNA Fingerprinting may be worthwhile. Such an integration would require further development and evaluation, but it could be achieved with a concerted effort.

A few implementation details are worth mentioning. First, susieLMM reuses the single-effect updates from susieR and adds a variance component update tailored to the mixed-model likelihood, keeping the package relatively lean and modular. Second, after eigendecomposing **Σ**, our variance component update reduces to a bounded one-dimensional optimization, which can be solved efficiently. SuSiE-inf is a special case of susieLMM when **Σ** ∝ **XX**^*t*^. However, even in this special case, SuSiE-inf uses alternating method-of-moments updates to estimate variance components. This distinction may contribute to their different numerical behavior, where 15 of 100 SuSiE-inf runs did not converge (Figure 4). Thus, even closely related models can behave differently in practice because of subtle algorithmic differences.

A practical consideration for susieLMM is its dependency on an accurately estimated **Σ**. In perturb-seq experiments, **Σ** can be estimated due to the abundance of NTCs and DMSO controls, although the accuracy of these estimates have not been precisely established due to the noisy nature of these datasets. Fortunately, we saw that susieLMM remains fairly robust when 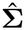 is estimated (Figures 3, 4, and S1). We also saw that **Σ** may appear very similar to the identity (off-diagonal elements ≈ 0.005 and ≈ 0.1 in our 2 real-data examples), yet may be crucial for FDR calibration (Figure 4). This suggests that in a high-dimensional regime, small effects multiply, and ignoring these seemingly negligible correlations can lead to false positives.

As perturbation atlases expand, accounting for shared transcriptional variation will be important for distinguishing specific perturbation signals from background structure. susieLMM provides a practical framework for incorporating gene-gene dependencies into sparse regression, supporting its integration into RNA fingerprinting and related perturbation-mapping workflows.

## 5 Software Availability

**Git repository**: https://github.com/genentech/susieLMM

**Reproducibility scripts**: Available at https://github.com/Genentech/susieLMM/tree/main/inst/manuscript.

## 6 Competing interests

All authors are employees of Genentech, Inc., a subsidiary of F. Hoffmann-La Roche AG.

## 7 Funding

All funding came from Genentech, Inc. which employs the authors.

## 8 Acknowledgements

The authors would like to thank Huwenbo Shi and Bryce van de Geijn for their written feedback, which significantly improved the quality of this manuscript. We also thank Jie Sheng, Thao Nguyen, Anne Biton, Oana Ursu, Camilo Espinosa Bernal, Emily Wheeler, and the broader AIBT (AI for Biology and Translation) department for preliminary testing of the package and for useful discussions during this work.

Portions of the susieLMM software and manuscript preparation were assisted by large language models. All mathematical derivations, study design choices, analyses, code, and manuscript text were reviewed and finalized by the authors, who take full responsibility for the content.

## Notes

https://github.com/Genentech/susieLMM

### Summary of Updates

Add ORCIDs to authors. Previously, only Benjamin Chu had ORCIDs.

